# Variant density shapes runs of homozygosity length distributions: implications for conservation management

**DOI:** 10.64898/2026.12.12.773532

**Authors:** Flavio Augusto da Silva Coelho, Micheline Manseau, Paul J. Wilson

## Abstract

Runs of homozygosity (ROHs) are increasingly used in wildlife studies to quantify inbreeding extent and infer demographic history. However, ROH detection depends heavily on variant density and the analytical method used, which can lead to inaccurate assessments of population status and inappropriate conservation and management decisions. To evaluate the findings of Bourbon et al. (2026), we compared ROH detection in caribou (*Rangifer tarandus*) in western Canada using whole-genome sequencing (WGS) data mapped to two reference genomes (~19.5–21 million single-nucleotide polymorphisms; SNPs) and three SNP array datasets (~29,000–48,000 SNPs). We assessed ROHs using PLINK and detectRUNS, with the latter matching the method of Bourbon et al. (2026).

Although the estimates of the proportion of the genome contained within ROHs (FROH) were similar across datasets, ROH length distributions differed significantly. In the WGS data, approximately 90% of ROHs were shorter than 1 Mb and accounted for most of the total length. In contrast, array-derived SNPs detected fewer, longer tracts, with 90% shorter than 5 Mb. This pattern is consistent with reduced power to detect short ROHs and the potential merging of adjacent segments into longer tracts at lower marker densities. Results were consistent across the two WGS datasets, although mapping to the caribou reference genome yielded fewer ROHs than mapping to the higher-quality reindeer assembly.

Our results suggest that SNP arrays may be suitable for comparisons of overall genomic inbreeding among populations, but ROH counts and length distributions should be interpreted cautiously. Relying on these metrics alone to infer recent inbreeding, genetic risk, or demographic history may lead to inaccurate conclusions. These findings highlight the importance of considering marker density and genotyping approaches when interpreting ROH-based estimates in wildlife conservation.

## 1. Introduction

Runs of homozygosity (ROHs) have become an important tool in conservation genomics for studying genetic diversity loss and assessing its potential effects on fitness, including inbreeding depression, without relying on pedigree data (Brüniche-Olsen et al., 2018; Ceballos et al., 2018b; Shafer & Kardos, 2025). ROHs are stretches of the genome where the two copies of a chromosome are homozygous and can be either identical by descent (IBD), inherited from a common ancestor, or identical by state (IBS), in which the two haplotypes carry identical alleles by chance rather than through recent common ancestry (Brüniche-Olsen et al., 2018; Kardos et al., 2017). Longer ROHs reflect recent parental relatedness and are more likely to expose deleterious recessive alleles. In contrast, shorter ROHs, broken up by recombination over time, reflect older ancestry and historical bottlenecks, allowing more time for selection to purge deleterious variation (Ceballos et al., 2018b; Clarke et al., 2026; Kyriazis et al., 2025; Stoffel et al., 2021). Although longer ROHs have a stronger effect on inbreeding depression, shorter ROHs also matter, especially when purging is incomplete and mildly deleterious variants are retained (Clarke et al., 2026; Grossen et al., 2020; Stoffel et al., 2021). Accurate estimates of both the proportion of the genome in ROHs (FROH) and their length distribution are therefore important for conservation, as errors can affect interpretations of population history and genetic risk and, ultimately, management decisions.

ROHs can be detected using two main approaches: model- and observation-based methods (Ceballos et al., 2018b; Shafer & Kardos, 2025). Model-based approaches, such as hidden Markov models, infer ROHs by descent using statistical models (Lavanchy & Goudet, 2023; Shafer & Kardos, 2025). Observation-based methods scan genotypes either within a fixed, overlapping sliding window or sequentially across consecutive variants, applying user-defined thresholds (e.g., minimum SNP counts, minimum segment lengths, and permitted heterozygous or missing genotypes) to call ROHs, while assuming sites not present in the dataset are homozygous. Across methods, inference depends on variant density, sequencing depth, parameter choices, population history, and reference genome quality (Brüniche-Olsen et al., 2018; Ceballos et al., 2018a; Ceballos et al., 2018b; Lan et al., 2025; Lavanchy & Goudet, 2023; Shi et al., 2026; Taylor et al., 2026). Low- to medium-density SNP arrays often offer a cost-effective way to monitor populations. However, low marker density can reduce power to detect ROHs accurately and cause adjacent segments to merge, creating artificially long ROHs (Ferenčaković et al., 2013; Lavanchy & Goudet, 2023; Moghbeli Damane et al., 2025; Shafer & Kardos, 2025).

Caribou (*Rangifer tarandus*, also known as reindeer in Eurasia) have a broad distribution in North America and maintain high overall genetic diversity. However, they also retain a high genetic load, with little evidence of increased purging across their nine phylogenomic lineages, spanning both the North American (NAL) and Beringian–Eurasian (BEL) lineages, even in inbred populations (Taylor et al., 2024). Accurate estimates of inbreeding and runs of homozygosity (ROH) length distributions are therefore critical for conservation management. In western Canada, caribou have experienced widespread habitat disturbance, declining abundance, and reduced connectivity in recent decades, especially within the distributions of the Central–South Mountain (CSM) and Pink Mountain–Graham (PMG) lineages (Taylor et al., 2024). Many local populations are now small and isolated and require active conservation interventions while habitat restoration progresses over decades (Calvert et al., 2026; Deakin et al., 2026; Lamb et al., 2025; McNay et al., 2026).

Recently, ROHs across British Columbia caribou populations were analyzed using a ~34k SNP array, and high levels of inbreeding (FROH) and a predominance of long ROHs were reported (Bourbon et al., 2026). However, we hypothesize that low marker density may have contributed to these estimates, as adjacent ROHs may have been merged due to sparse SNP distribution. Moreover, the SNP array developed by Carrier et al. (2022) was designed primarily using individuals from NAL (~90% of the individuals), which is distributed across central and eastern Canada (Taylor et al., 2024). In contrast, BEL, which encompasses caribou from western North America and reindeer across Eurasia and harbours the majority of genetic diversity within the species (Flagstad & Røed, 2003; Klütsch et al., 2012; Taylor et al., 2024; Taylor et al., 2021), had minimal representation (~10% total: ~5% Eurasian reindeer and only ~5% from western Canada, including just a single sample from British Columbia). The array variants are therefore biased toward NAL populations that may be fixed in BEL, which could further distort ROH length estimates (Albrechtsen et al., 2010; Geibel et al., 2021; Lachance & Tishkoff, 2013). Here, we compare whole-genome sequencing (WGS; ~19.5–21 million single-nucleotide polymorphisms; SNPs) and SNP array datasets (~29–48 thousand SNPs) across 11 British Columbia caribou populations using two reference assemblies (caribou and reindeer) and two observation-based callers, PLINK (Purcell et al., 2007) and detectRUNS (Biscarini et al., 2019), to assess how variant density, assembly contiguity, and method choice affect FROH, ROH counts, and length distributions.

## 2. Methods

### 2.1. Whole-genome data processing and filtering

We used 16 previously published high-coverage genomes (Table S1; Taylor et al., 2024; Taylor et al., 2021) from 11 British Columbia populations that were also studied in Bourbon et al. (2026). Sequencing adapters were removed with Trimmomatic v0.39 (Bolger et al., 2014), retaining reads longer than 36 bp. To assess the effect of reference genome choice on ROH detection, we aligned the trimmed reads to both the Svalbard reindeer reference genome (GCA_949782905.1; Dussex et al., 2023) and a caribou reference genome (GCA_019903745.2; Prunier et al., 2022) using Bowtie2 v2.5.4 (Langmead & Salzberg, 2012). SAM files were converted to BAM format and sorted with SAMtools v1.22 (Li et al., 2009), and duplicate reads were removed with Picard v.3.1 (PicardToolkit, 2019). Mean sequencing depth was calculated with SAMtools v1.22 (Li et al., 2009) after duplicate removal; all genomes had a depth greater than 14×. Variants were called with HaplotypeCaller in the Genome Analysis Toolkit (GATK v4.6.1; Van der Auwera & O’Connor, 2020). The resulting genomic variant call format (gVCF) files were combined with CombineGVCFs and jointly genotyped with GenotypeGVCFs. Using BCFtools v1.22 (Danecek et al., 2021), we removed insertions–deletions (indels) and low-quality sites (QUAL < 20), masked low-depth (DP < 5), excessively high-depth (DP > 54, exceeding twice the mean sequencing depth 27x), and low-quality (GQ < 20) genotypes, and retained only biallelic autosomal SNPs with no missing data (F_MISSING = 0). The final VCFs contained 21 million and 19.5 million SNPs for the reindeer and caribou references, respectively.

### 2.2. Remapping array SNPs and extracting sites from sequencing data

To evaluate the SNP array developed by Carrier et al. (2022), we remapped the array probes to both reference genomes, following Deakin et al. (2026). We used SAMtools v1.22 (Li et al., 2009) to obtain the coordinates of mapped SNPs and BCFtools v1.22 (Danecek et al., 2021) to extract overlapping sites from the high-coverage WGS VCFs. Our final extracted SNP datasets contained 28,890 SNPs (caribou reference) and 48,392 SNPs (reindeer reference) across the 34 autosomes. We also reanalyzed the empirical SNP array dataset from Bourbon et al. (2026), retaining only the 11 overlapping populations and excluding the X chromosome. Unlike Bourbon et al. (2026), we omitted Hardy– Weinberg equilibrium filtering to avoid removing informative polymorphic sites across structured and inbred populations and biasing ROH detection (Meyermans et al., 2020; Pearman et al., 2022), retaining 34,714 autosomal SNPs (hereafter ~35k SNPs, vs. 33,346 SNPs in the original study).

### 2.3. *Runs of homozygosity (ROH) detection and* FROH *estimation*

We identified ROHs across all WGS and SNP array datasets using PLINK v1.9 (Purcell et al., 2007). To enable a direct comparison with Bourbon et al. (2026), we also called ROHs on the SNP array datasets using the R package detectRUNS v0.9.6 (Biscarini et al., 2019). For the WGS datasets, we applied the PLINK parameters proposed by Taylor et al. (2024) (--homozyg-snp 100, --homozyg-density 20, --homozyg-kb 100, --homozyg-gap 1000, --homozyg-window-snp 100, --homozyg-window-het 1, and --homozyg-window-missing 5), except that we retained PLINK’s default setting (no upper limit on total heterozygous sites per ROH, rather than --homozyg-het 3) to avoid artificially breaking long ROHs. For the SNP arrays, to account for lower marker density, we reduced the minimum SNP requirement to --homozyg-snp 20 and relaxed the maximum inverse density to --homozyg-density 100; testing higher --homozyg-density thresholds did not affect ROH detection (Table S4). To evaluate PLINK’s accuracy at lower marker densities, we ran detectRUNS on the SNP array datasets using the consecutive-SNP method (as opposed to PLINK, which relies on an overlapping sliding window) with the parameters proposed by Bourbon et al. (2026) (minSNP 20, maxOppRun 2, maxMissRun 2, and minLengthBps 100000). The proportion of ROH along the genome (FROH) was calculated as the total length of ROHs divided by the total autosomal length of the corresponding reference genome: 2,473,936,126 base pairs (bp) for datasets mapped to the reindeer reference (WGS and the 48k SNP array) and 1,985,927,333 bp for datasets mapped to the caribou reference (WGS and the 29k and 35k SNP arrays). To examine ROH length distributions, we classified ROHs into the size categories used by Bourbon et al. (2026): short (0.3–<2 Mb), short–medium (2–<4 Mb), medium (4–<6 Mb), medium–long (6–<8 Mb), and long (≥ 8 Mb), and added a new short category (0.1–<0.3 Mb) to capture shorter tracts detected only with WGS due to variant density.

## 3. Results and discussion

Across the 11 caribou populations examined, individual FROH_100kb_ and total ROH length were broadly consistent between WGS and SNP array datasets when analyzed with PLINK (Fig. 1a; Pearson’s *r* = 0.98– 1.00, Spearman’s *rho* = 0.96–0.98; Suppl. Table 2-6). Within the SNP array datasets, estimates were also correlated between PLINK and detectRUNS (Suppl. Fig. 1a; Pearson’s *r* = 1.00, Spearman’s *rho* = 0.97– 0.99). Although evaluated across 16 individuals, these patterns suggest that low-density SNP arrays (<50,000 SNPs) can capture relative differences in total autozygosity among individuals and populations (Fig. 1).

**Fig. 1.**
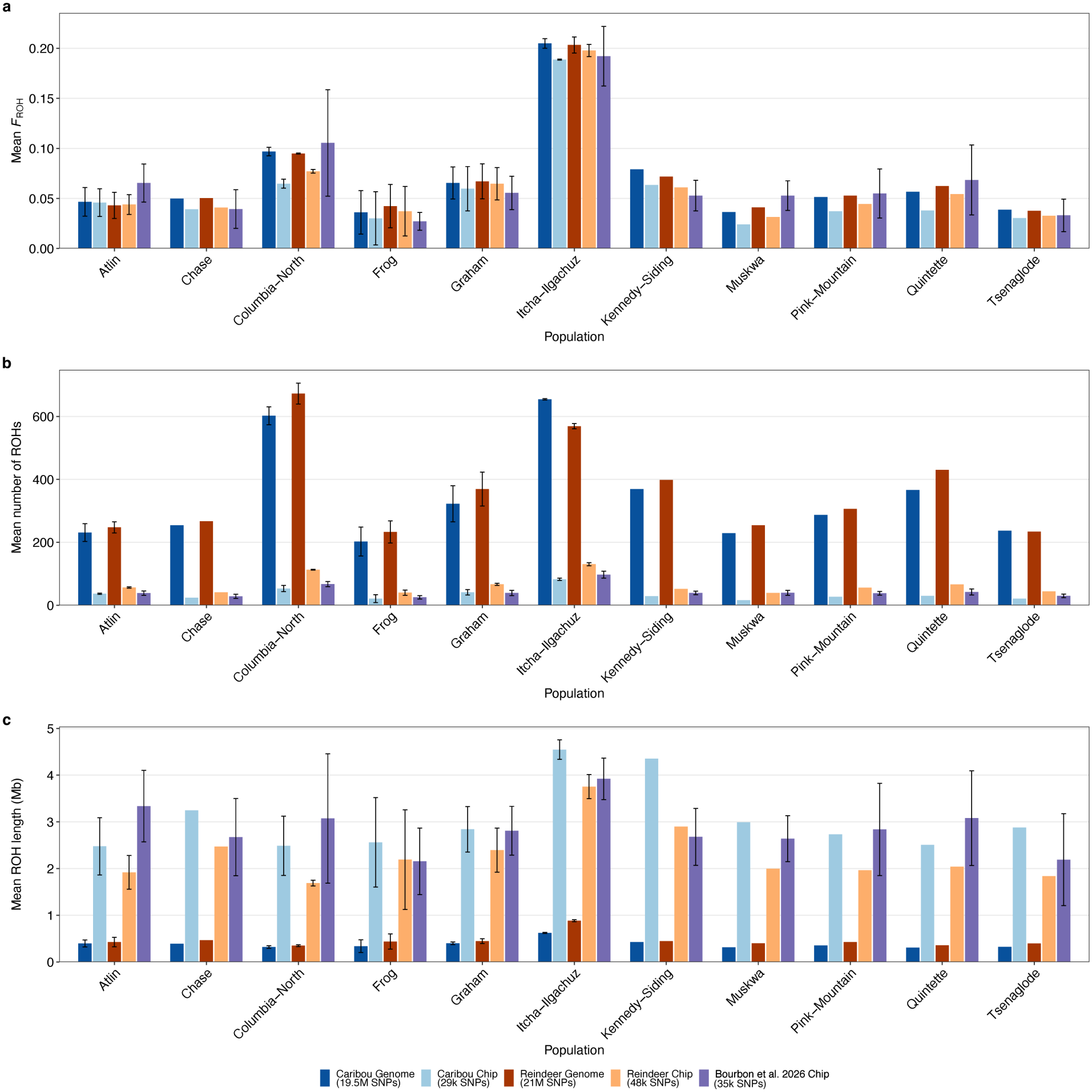
Comparison of runs of homozygosity (ROH) metrics across 11 British Columbia caribou (*Rangifer tarandus*) populations inferred using PLINK across whole-genome sequencing (WGS) and SNP array datasets. (a) Mean genomic inbreeding coefficient (FROH), (b) mean number of detected ROHs per individual, and (c) mean ROH tract length (Mb). Datasets include WGS aligned to the caribou reference genome (19.5M SNPs; dark blue) and the Svalbard reindeer reference genome (21M SNPs; dark brown), overlapping SNP array sites extracted from those alignments (29k SNPs, light blue; 48k SNPs, light orange), and the empirical ~35k SNP array dataset from Bourbon et al. (2026) (purple). Bars represent population means and error bars indicate ± 1 SE across individuals (absent where n = 1 in the WGS datasets).

However, the number of ROHs and their lengths differed substantially among datasets (Fig. 1b,c, Fig. 2). Compared with the WGS datasets (~8,488–9,819 SNPs/Mb), the same-reference SNP array (~14.6–19.4 SNPs/Mb; Fig. 1b) detected up to nine times fewer ROHs per individual (379.4 ± 160.2 vs. 69.4 ± 33.0 ROHs for the reindeer reference, and 360.4 ± 169.8 vs. 38.4 ± 21.0 ROHs for the caribou reference). Even within the array datasets, the higher-density reindeer array (~19.4 SNPs/Mb; ~48k SNPs) detected more ROHs than the caribou array (~14.6 SNPs/Mb; ~29k SNPs) in the same individuals. WGS also detected, on average, more than six times as many ROHs as reported for the same populations by Bourbon et al. (2026). For the same individuals and reference genome, mean ROH length was up to eight times greater in the SNP array datasets than in the WGS datasets (Fig. 1c; 2,318.7 ± 718.4 vs. 473.9 ± 172.0 kb for the reindeer reference, and 3,033.1 ± 835.4 vs. 392.1 ± 105.7 kb for the caribou reference). Mean ROH length in Bourbon et al. (2026) was also greater than in the WGS datasets (3,091.5 ± 983.6 kb) across the same populations. Although our dataset included different individuals from the same populations as Bourbon et al. (2026), overall ROH counts and lengths were consistent across the SNP array datasets, suggesting that individual sampling had minimal effect on the broad patterns observed.

**Fig. 2.**
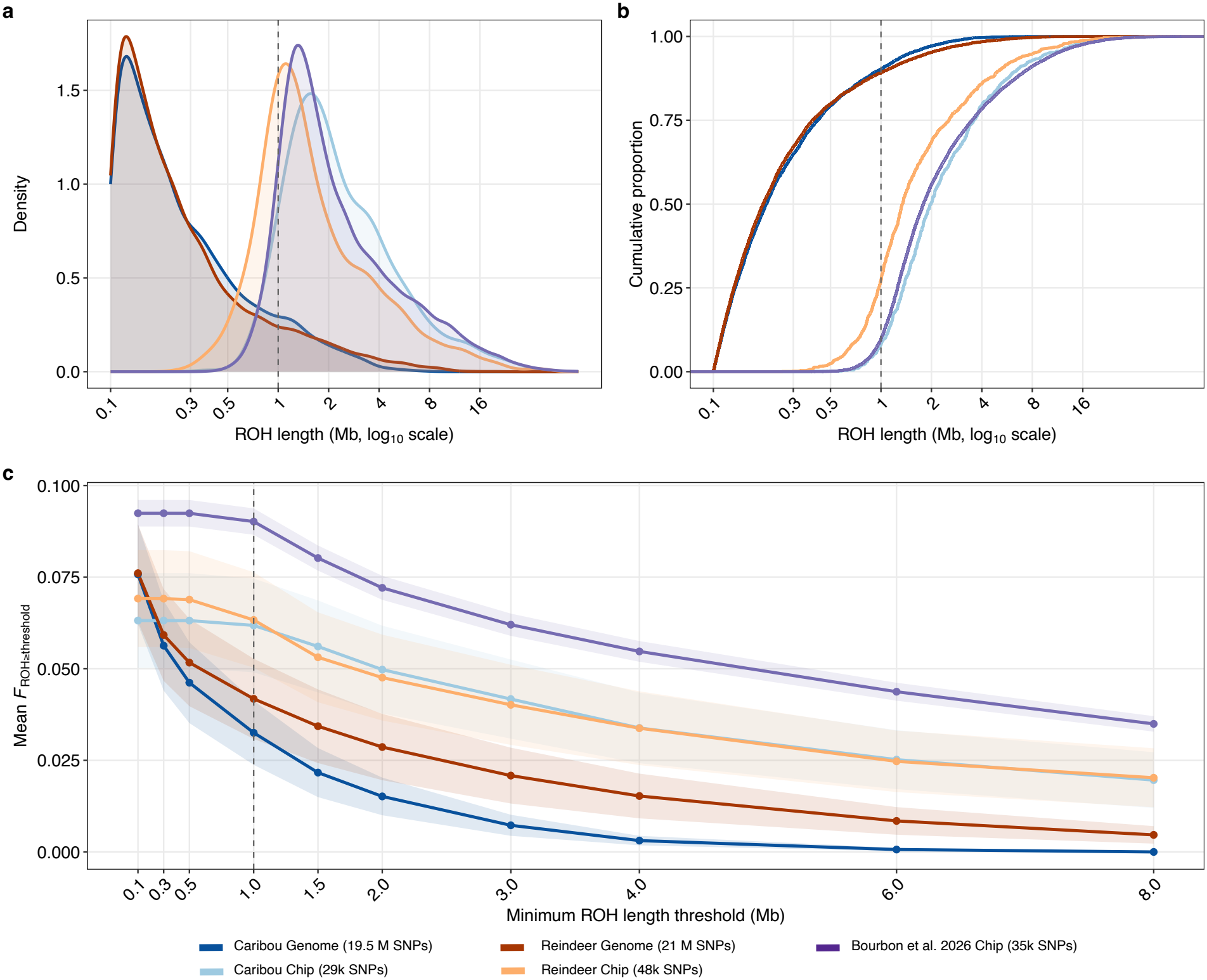
ROH length distributions and cumulative genomic inbreeding (FROH) across variant densities in PLINK. (a) Kernel density distributions and (b) empirical cumulative distribution functions (ECDF) of individual ROH lengths (Mb, log10 scale) across WGS (19.5M and 21M SNPs) and SNP array datasets (29k, 48k, and 35k SNPs). (c) Mean FROH ≥ threshold across increasing minimum ROH length cutoffs (0.1–8.0 Mb), with shaded bands representing ± 1 SE across individuals. Vertical dashed lines mark 1.0 Mb.

When the SNP array datasets were reanalyzed with detectRUNS using the consecutive-SNP method proposed by Bourbon et al. (2026) and the same parameters, more ROHs per individual were detected than with PLINK’s sliding-window approach across all 11 populations and all three arrays (Suppl. Fig. 1b). This contrasts with previous studies reporting that PLINK overestimates ROH counts relative to consecutive-SNP calling at the same variant density (Bourbon et al., 2026; Smaragdov, 2023). Compared with high-density WGS datasets, neither method produced accurate ROH length or count estimates from SNP arrays (Suppl. Fig. 1c, 2); length overestimation also occurred in stitchbirds (hihi; *Notiomystis cincta*) when comparing whole-genome sequencing with SNP arrays and RADseq (Duntsch et al., 2021).

Partitioning ROHs into length classes revealed why FROH remained stable despite large shifts in tract counts and mean lengths. In the WGS datasets, nearly two-thirds of detected segments fell into the very short class (0.1–<0.3 Mb; 64.9% in the caribou alignment and 66.9% in the reindeer alignment, Fig. 2a,b; Suppl. Fig. 3–5), and more than 95% of tracts were shorter than 2 Mb (97.2% and 95.3%, respectively). Array-based FROH was dominated by long segments: tracts longer than 8 Mb accounted for 29.3% to 37.8% of total ROH length across the three SNP array datasets (mean FROH_>8 Mb_ = 0.020–0.035), compared with just 6.1% in the reindeer WGS dataset (FROH_>8 Mb_ = 0.0047) and 0% in the caribou WGS dataset. This shift toward longer tracts in the SNP array datasets reflects lower marker density and the observation-based calling approach, regardless of whether sliding-window or consecutive-SNP calling was applied (Suppl. Fig. 3–8).

### Effects of variant density, calling method, and reference genome contiguity

ROHs can be accurately detected only when SNP density is sufficient, especially for observation-based callers such as PLINK and detectRUNS. Because ungenotyped heterozygous sites go undetected, low-density SNP arrays can underestimate ROH counts, merge adjacent homozygous segments, and overestimate ROH segment lengths (Duntsch et al., 2021). For our WGS datasets, we set the PLINK overlapping sliding window size to 100 SNPs, spanning ~11.8 kb in the reindeer reference and ~10.2 kb in the caribou reference, with at most one heterozygous site allowed per window. By contrast, on the low-density SNP arrays, setting both the sliding window and minimum threshold to 20 SNPs, similar to Bourbon et al. (2026), covers ~1.0 Mb in the reindeer array and ~1.37 Mb in the caribou array. Because neither PLINK’s 20-SNP sliding window nor detectRUNS’s consecutive-SNP scan can call an ROH across fewer than 20 SNPs, both methods miss short ROHs (<1 Mb) on SNP arrays (Fig. 2; Suppl. Fig. 2-8). Moreover, because 20 consecutive SNPs are far more likely to appear homozygous by chance (identity-by-state) than 100 SNPs, false-positive calls on low-density SNP arrays further inflate measured ROH lengths (Lencz et al., 2007; Purfield et al., 2012).

Between the two WGS datasets, the reindeer assembly recovered slightly more and longer ROHs than the caribou assembly, despite its lower autosomal SNP density (~8,488 vs. ~9,819 SNPs/Mb). Assembly contiguity can therefore limit ROH detection even when variant density is high. This is consistent with previous studies showing that fragmented draft assemblies artificially break extended autozygosity tracts at contig and scaffold boundaries (Brüniche-Olsen et al., 2018; Lan et al., 2025; Shi et al., 2026), and the caribou reference’s lower contiguity reduced recovery of long ROHs. Although both assemblies have a scaffold N50 exceeding 50 Mb (reindeer: 69.9 Mb; caribou: 54.5 Mb), their contig N50 values differ substantially: 22.5 Mb for the reindeer assembly versus 168.8 kb for the caribou assembly (~133-fold lower), so the caribou assembly contains more internal gaps that interrupt continuous ROH calls (Brüniche-Olsen et al., 2018; Prasad et al., 2022). This reduced completeness is also reflected in the total length of the autosomes (~2.5 Gb in the reindeer assembly vs. ~2.0 Gb in the caribou assembly). In addition to assembly fragmentation, differences between conspecific and heterospecific read mapping, total assembled autosomal span, and higher autosomal SNP density in the caribou alignment (~9,819 vs. ~8,488 SNPs/Mb) may also elevate apparent local heterozygosity and increase the rate at which heterozygous sites prematurely terminate long ROH tracts.

## 4. Conservation implications

Together, these findings have important implications for interpreting demographic history and guiding conservation management for caribou in western Canada. While Bourbon et al. (2026) interpreted the prevalence of long ROHs (>8 Mb) on the ~35k SNP array as evidence of widespread, recent close-relative mating, our high-density WGS comparisons indicate that much of this long-tract signal reflects the artificial merging of shorter, historical segments (<1–2 Mb), even in inbred populations such as Itcha-Ilgachuz. This distinction is important because caribou carry a high genetic load with limited purging, even in historically isolated populations (Taylor et al., 2024). Overall, FROH remains useful, but without an accurate ROH length distribution, it cannot distinguish recent from historical inbreeding, which can lead to misplaced management priorities.

Interpreting array-derived FROH > 0.1 alongside linkage-disequilibrium effective population size (Ne) estimates as evidence that subpopulations have limited capacity to recover, even with habitat restoration (Bourbon et al., 2026), risks undervaluing habitat protection and landscape connectivity. It also prematurely favours intensive, costly interventions such as genetic rescue or translocations, even though Bourbon et al. (2026) note that previous caribou translocations have had limited success. This concern extends beyond British Columbia, as populations with the NAL and Arctic (ARC) lineages also show overall FROH_100kb_ > 0.1 (Taylor et al., 2024). This limitation also affects other wildlife species, as reduced-representation sequencing (72%) and targeted SNP genotyping (8%) together account for 80% of genetic data types used in applied conservation studies, compared with whole-genome sequencing (16%; Bergman et al., 2026).

Because the array produced by Carrier et al. (2022) was derived primarily from caribou in the North American Lineage (NAL), the reduced polymorphic variant density in the Beringian-Eurasian Lineage (BEL) can exacerbate tract merging and inflate apparent recent inbreeding, potentially distorting the prioritization of genetic risk across the hierarchical clusters identified by Deakin et al. (2026). Therefore, when low-density SNP arrays are used to detect ROHs without proper validation, interpretation should be limited to overall FROH. Combining these genomic estimates with direct demographic data provides a stronger basis for conservation decisions than array-derived thresholds alone. Habitat protection and landscape connectivity should remain central to caribou recovery.

## Acknowledgements

We would like to thank the Digital Research Alliance of Canada for their high-performance computing resources.

## Data Accessibility

Raw reads for 16 high-coverage genomes used in this study have been deposited in the NCBI Sequence Read Archive (SRA) under PRJNA1040806 and PRJNA754521. All scripts used for analyses are available at the following GitHub URL: https://github.com/flavioascoelho/BC_Caribou_Analyses

