## Supplementary Figures for "Variant density shapes runs of homozygosity length distributions: implications for conservation management"



| | |
|---|---|
| Supplementary Figures Legends | **2** |
| Suppl. Fig. 1. Comparison of ROH estimates between PLINK (sliding-window approach) and detectRUNS (consecutive-SNP approach) across the three SNP array datasets (caribou 29k SNPs, reindeer 48k SNPs, and Bourbon et al. 2026 35k SNPs) in 11 British Columbia caribou populations. | **3** |
| Suppl. Fig. 2. Comparison of ROH length distributions and cumulative FROH between PLINK and detectRUNS across SNP array datasets. | **4** |
| Suppl. Fig. 3. Mean genomic inbreeding (FROH) partitioned across six ROH length classes (0.1–<0.3, 0.3–<2, 2–<4, 4–<6, 6–<8, and ≥ 8 Mb) – PLINK. | **5** |
| Suppl. Fig. 4. Mean number of detected ROHs per individual partitioned across six ROH length classes - PLINK. | **6** |
| Suppl. Fig. 5. Mean individual ROH tract length (Mb) within each of the six ROH length classes - PLINK. | **7** |
| Suppl. Fig. 6. Comparison of mean FROH across six ROH length classes between PLINK and detectRUNS. | **8** |
| Suppl. Fig. 7. Comparison of mean number of detected ROHs per individual across six ROH length classes between PLINK and detectRUNS. | **9** |
| Suppl. Fig. 8. Comparison of mean individual ROH tract length (Mb) within each of the six ROH length classes between PLINK and detectRUNS. | **10** |

### Supplementary Figures Legends

**Suppl. Fig. 1. Comparison of ROH estimates between PLINK (sliding-window approach) and detectRUNS (consecutive-SNP approach) across the three SNP array datasets (caribou 29k SNPs, reindeer 48k SNPs, and Bourbon et al. 2026 35k SNPs) in 11 British Columbia caribou populations.** (a) Mean FROH, (b) mean number of ROHs per individual, and (c) mean ROH tract length (Mb). Bars represent population means and error bars indicate ± 1 SE across individuals (absent where n = 1)

**Suppl. Fig. 2. Comparison of ROH length distributions and cumulative FROH between PLINK and detectRUNS across SNP array datasets.** (a) Kernel density distributions and (b) empirical cumulative distribution functions (ECDF) of ROH lengths (Mb, log10 scale). (c) Mean FROH ≥ threshold across minimum ROH length cutoffs (0.1–8.0 Mb), with shaded bands showing ± 1 SE across individuals. Vertical dashed lines mark 1.0 Mb.

**Suppl. Fig. 3. Mean genomic inbreeding (FROH) partitioned across six ROH length classes (0.1–<0.3, 0.3–<2, 2–<4, 4–<6, 6–<8, and ≥ 8 Mb) in PLINK.** (a) caribou WGS (19.5M SNPs), (b) reindeer WGS (21M SNPs), (c) caribou SNP array (29k SNPs), (d) reindeer SNP array (48k SNPs), and (e) Bourbon et al. (2026) SNP array (35k SNPs). Error bars indicate ± 1 SE across individuals.

**Suppl. Fig. 4. Mean number of detected ROHs per individual partitioned across six ROH length classes in PLINK.** (a) caribou WGS (19.5M SNPs), (b) reindeer WGS (21M SNPs), (c) caribou SNP array (29k SNPs), (d) reindeer SNP array (48k SNPs), and (e) Bourbon et al. (2026) SNP array (35k SNPs). Error bars indicate ± 1 SE across individuals.

**Suppl. Fig. 5. Mean individual ROH tract length (Mb) within each of the six ROH length classes in PLINK.** (a) caribou WGS (19.5M SNPs), (b) reindeer WGS (21M SNPs), (c) caribou SNP array (29k SNPs), (d) reindeer SNP array (48k SNPs), and (e) Bourbon et al. (2026) SNP array (35k SNPs). Error bars indicate ± 1 SE across individuals.

**Suppl. Fig. 6. Comparison of mean FROH across six ROH length classes between PLINK (a, c, e) and detectRUNS (b, d, f) across the caribou SNP array (29k SNPs; a, b), reindeer SNP array (48k SNPs; c, d), and Bourbon et al. (2026) SNP array (35k SNPs; e, f).** Error bars indicate ± 1 SE across individuals.

**Suppl. Fig. 7. Comparison of mean number of detected ROHs per individual across six ROH length classes between PLINK (a, c, e) and detectRUNS (b, d, f) across the caribou SNP array (29k SNPs; a, b), reindeer SNP array (48k SNPs; c, d), and Bourbon et al. (2026) SNP array (35k SNPs; e, f).** Error bars indicate ± 1 SE across individuals.

**Suppl. Fig. 8. Comparison of mean individual ROH tract length (Mb) within each of the six ROH length classes between PLINK (a, c, e) and detectRUNS (b, d, f) across the caribou SNP array (29k SNPs; a, b), reindeer SNP array (48k SNPs; c, d), and Bourbon et al. (2026) SNP array (35k SNPs; e, f).** Error bars indicate ± 1 SE across individuals.

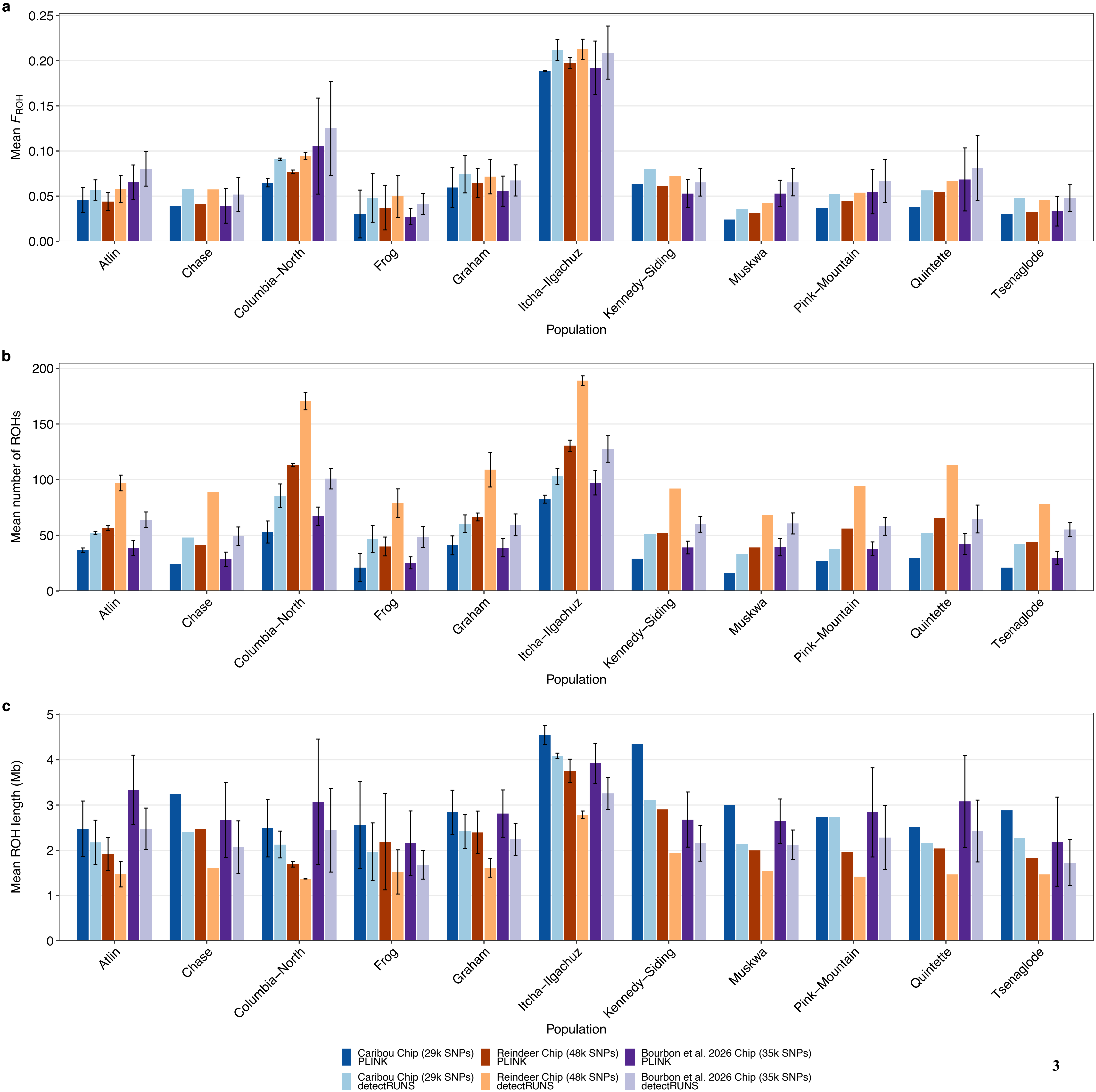

a
Mean $F_{ROH}$
0.25
0.20
0.15
0.10
0.05
0.00
Atlin
Chase
Columbia–North
Frog
Graham
Itcha–Ilgachuz
Kennedy–Siding
Muskwa
Pink–Mountain
Quintette
Tsenaglode
Population
b
Mean number of ROHs
200
150
100
50
0
Atlin
Chase
Columbia–North
Frog
Graham
Itcha–Ilgachuz
Kennedy–Siding
Muskwa
Pink–Mountain
Quintette
Tsenaglode
Population
c
Mean ROH length (Mb)
5
4
3
2
1
0
Atlin
Chase
Columbia–North
Frog
Graham
Itcha–Ilgachuz
Kennedy–Siding
Muskwa
Pink–Mountain
Quintette
Tsenaglode
Population
Caribou Chip (29k SNPs) PLINK
Caribou Chip (29k SNPs) detectRUNS
Reindeer Chip (48k SNPs) PLINK
Reindeer Chip (48k SNPs) detectRUNS
Bourbon et al. 2026 Chip (35k SNPs) PLINK
Bourbon et al. 2026 Chip (35k SNPs) detectRUNS

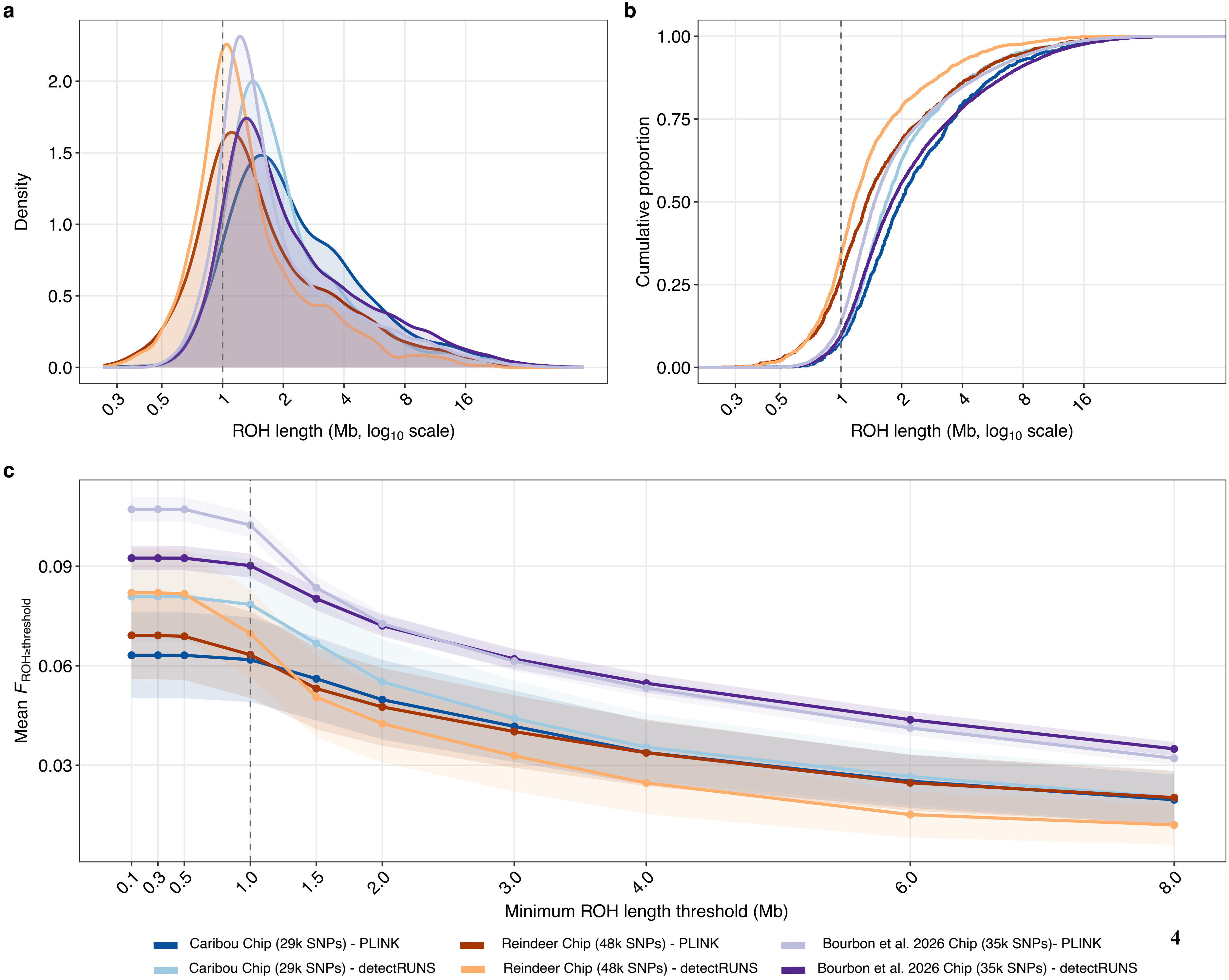

a
Density
0.0
0.5
1.0
1.5
2.0
0.3
0.5
1
2
4
8
16
ROH length (Mb, $log_{10}$ scale)
b
Cumulative proportion
0.00
0.25
0.50
0.75
1.00
0.3
0.5
1
2
4
8
16
ROH length (Mb, $log_{10}$ scale)
c
Mean $F_{ROH \geq threshold}$
0.03
0.06
0.09
0.1
0.3
0.5
1.0
1.5
2.0
3.0
4.0
6.0
8.0
Minimum ROH length threshold (Mb)
Caribou Chip (29k SNPs) - PLINK
Caribou Chip (29k SNPs) - detectRUNS
Reindeer Chip (48k SNPs) - PLINK
Reindeer Chip (48k SNPs) - detectRUNS
Bourbon et al. 2026 Chip (35k SNPs)- PLINK
Bourbon et al. 2026 Chip (35k SNPs) - detectRUNS

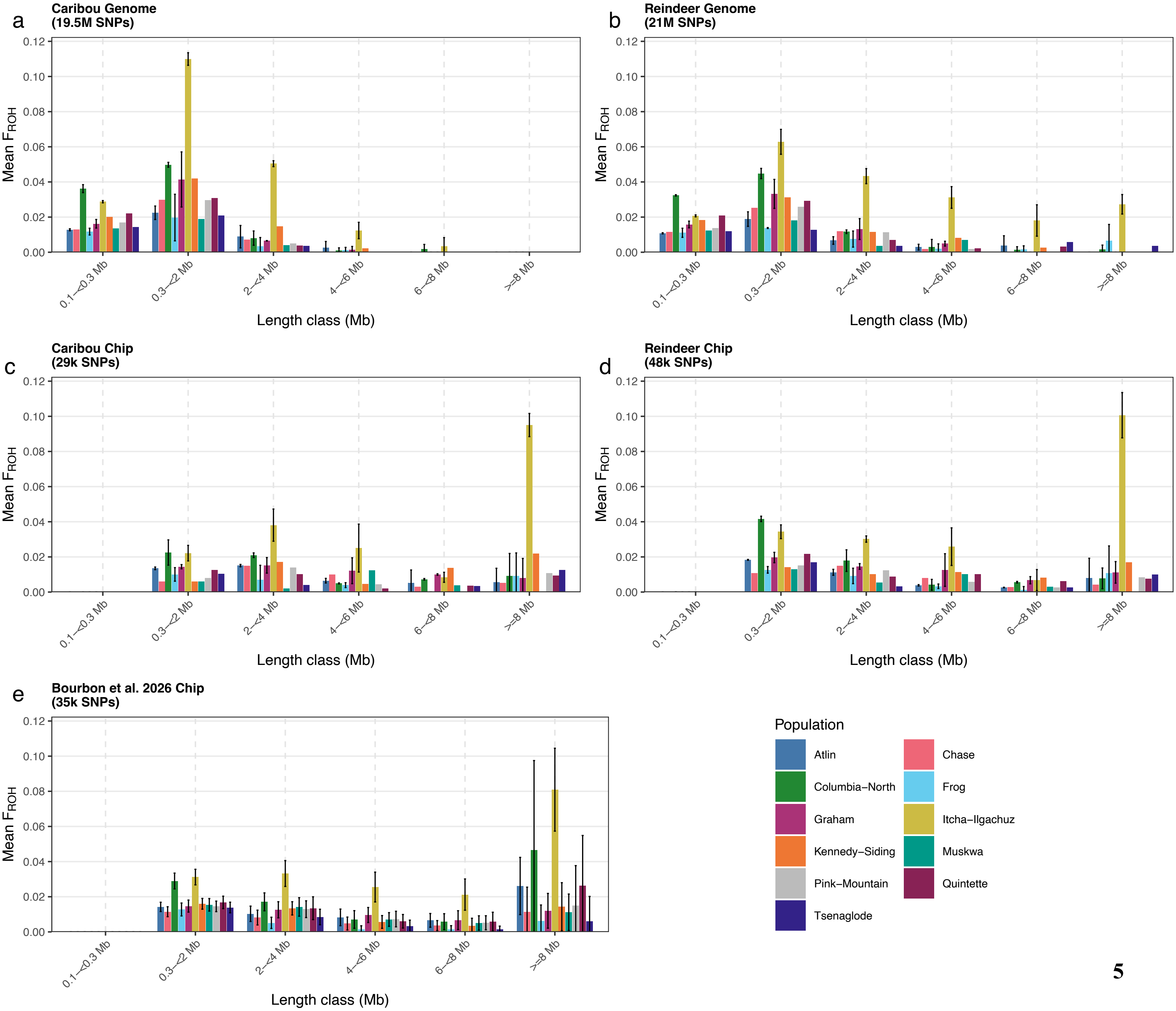

a
Caribou Genome
(19.5M SNPs)
Mean $F_{ROH}$
0.12
0.10
0.08
0.06
0.04
0.02
0.00
0.1–<0.3 Mb
0.3–<2 Mb
2–<4 Mb
4–<6 Mb
6–<8 Mb
>=8 Mb
Length class (Mb)
b
Reindeer Genome
(21M SNPs)
Mean $F_{ROH}$
0.12
0.10
0.08
0.06
0.04
0.02
0.00
0.1–<0.3 Mb
0.3–<2 Mb
2–<4 Mb
4–<6 Mb
6–<8 Mb
>=8 Mb
Length class (Mb)
c
Caribou Chip
(29k SNPs)
Mean $F_{ROH}$
0.12
0.10
0.08
0.06
0.04
0.02
0.00
0.1–<0.3 Mb
0.3–<2 Mb
2–<4 Mb
4–<6 Mb
6–<8 Mb
>=8 Mb
Length class (Mb)
d
Reindeer Chip
(48k SNPs)
Mean $F_{ROH}$
0.12
0.10
0.08
0.06
0.04
0.02
0.00
0.1–<0.3 Mb
0.3–<2 Mb
2–<4 Mb
4–<6 Mb
6–<8 Mb
>=8 Mb
Length class (Mb)
e
Bourbon et al. 2026 Chip
(35k SNPs)
Mean $F_{ROH}$
0.12
0.10
0.08
0.06
0.04
0.02
0.00
0.1–<0.3 Mb
0.3–<2 Mb
2–<4 Mb
4–<6 Mb
6–<8 Mb
>=8 Mb
Length class (Mb)
Population
Atlin
Chase
Columbia–North
Frog
Graham
Itcha–Ilgachuz
Kennedy–Siding
Muskwa
Pink–Mountain
Quintette
Tsenaglode

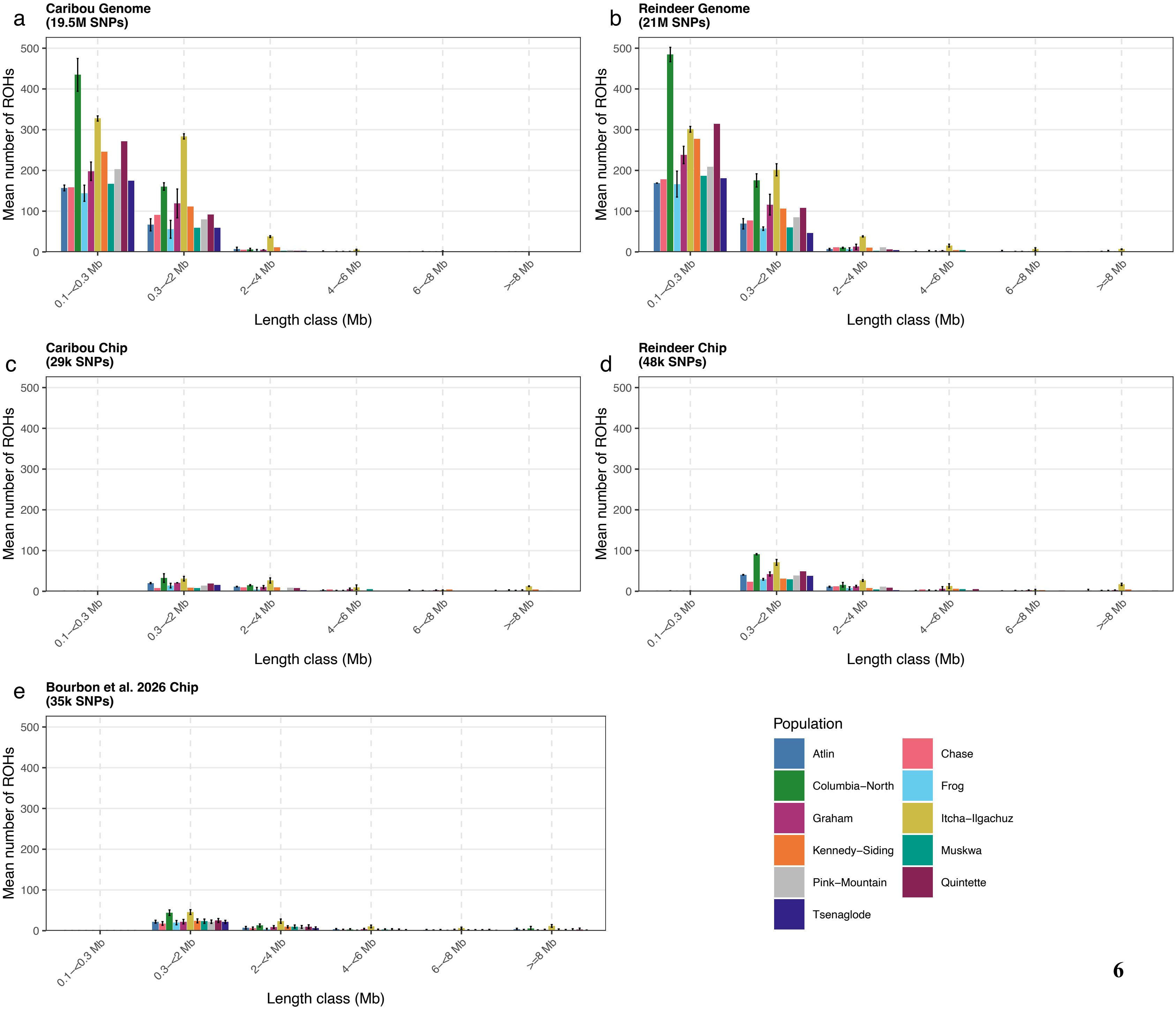

a
Caribou Genome
(19.5M SNPs)
Mean number of ROHs
500
400
300
200
100
0
0.1–<0.3 Mb
0.3–<2 Mb
2–<4 Mb
4–<6 Mb
6–<8 Mb
>=8 Mb
Length class (Mb)
b
Reindeer Genome
(21M SNPs)
Mean number of ROHs
500
400
300
200
100
0
0.1–<0.3 Mb
0.3–<2 Mb
2–<4 Mb
4–<6 Mb
6–<8 Mb
>=8 Mb
Length class (Mb)
c
Caribou Chip
(29k SNPs)
Mean number of ROHs
500
400
300
200
100
0
0.1–<0.3 Mb
0.3–<2 Mb
2–<4 Mb
4–<6 Mb
6–<8 Mb
>=8 Mb
Length class (Mb)
d
Reindeer Chip
(48k SNPs)
Mean number of ROHs
500
400
300
200
100
0
0.1–<0.3 Mb
0.3–<2 Mb
2–<4 Mb
4–<6 Mb
6–<8 Mb
>=8 Mb
Length class (Mb)
e
Bourbon et al. 2026 Chip
(35k SNPs)
Mean number of ROHs
500
400
300
200
100
0
0.1–<0.3 Mb
0.3–<2 Mb
2–<4 Mb
4–<6 Mb
6–<8 Mb
>=8 Mb
Length class (Mb)
Population
Atlin
Chase
Columbia–North
Frog
Graham
Itcha–Ilgachuz
Kennedy–Siding
Muskwa
Pink–Mountain
Quintette
Tsenaglode

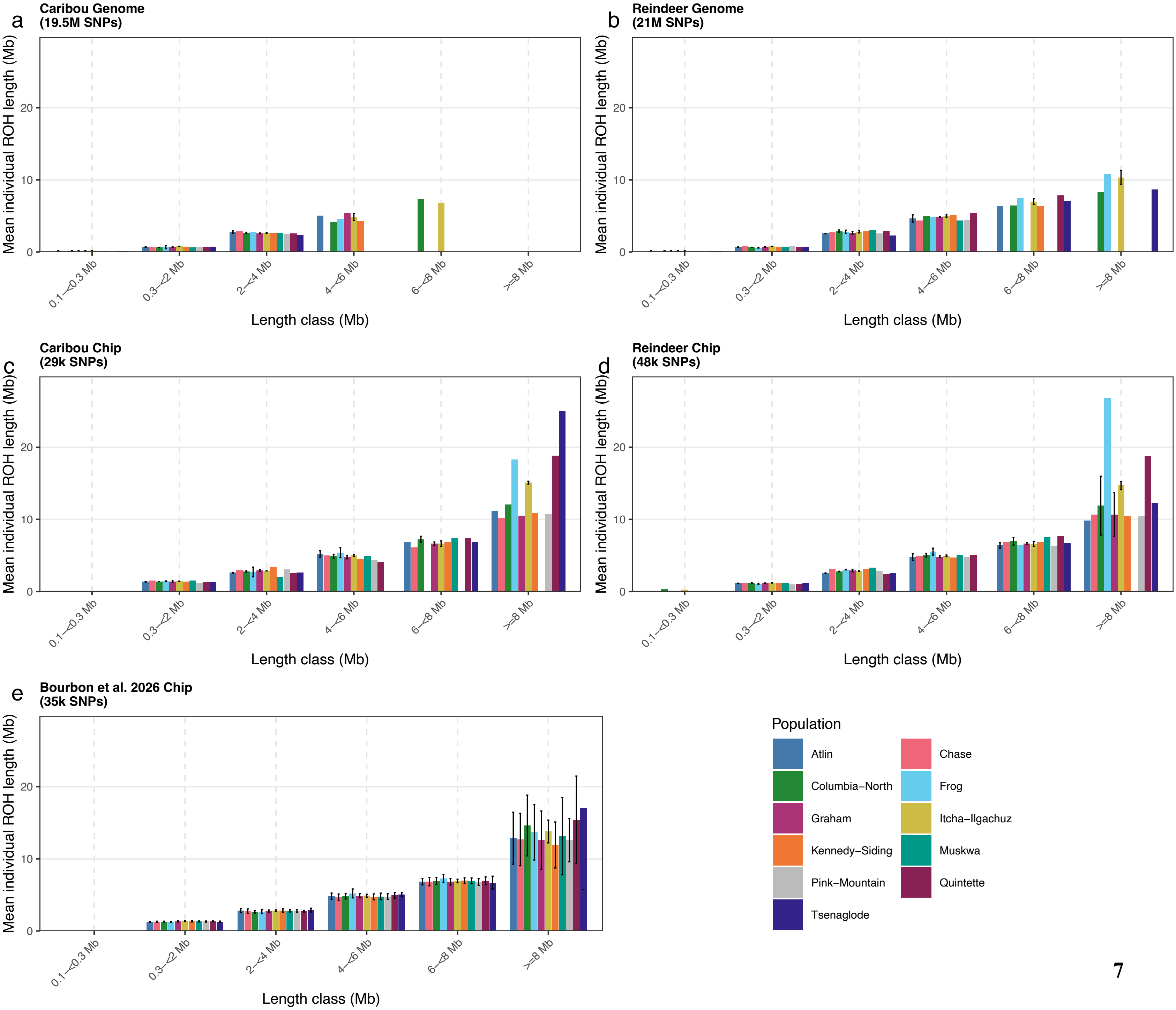

a
Caribou Genome
(19.5M SNPs)
Mean individual ROH length (Mb)
0
10
20
0.1–<0.3 Mb
0.3–<2 Mb
2–<4 Mb
4–<6 Mb
6–<8 Mb
>=8 Mb
Length class (Mb)
b
Reindeer Genome
(21M SNPs)
Mean individual ROH length (Mb)
0
10
20
0.1–<0.3 Mb
0.3–<2 Mb
2–<4 Mb
4–<6 Mb
6–<8 Mb
>=8 Mb
Length class (Mb)
c
Caribou Chip
(29k SNPs)
Mean individual ROH length (Mb)
0
10
20
0.1–<0.3 Mb
0.3–<2 Mb
2–<4 Mb
4–<6 Mb
6–<8 Mb
>=8 Mb
Length class (Mb)
d
Reindeer Chip
(48k SNPs)
Mean individual ROH length (Mb)
0
10
20
0.1–<0.3 Mb
0.3–<2 Mb
2–<4 Mb
4–<6 Mb
6–<8 Mb
>=8 Mb
Length class (Mb)
e
Bourbon et al. 2026 Chip
(35k SNPs)
Mean individual ROH length (Mb)
0
10
20
0.1–<0.3 Mb
0.3–<2 Mb
2–<4 Mb
4–<6 Mb
6–<8 Mb
>=8 Mb
Length class (Mb)
Population
Atlin
Chase
Columbia–North
Frog
Graham
Itcha–Ilgachuz
Kennedy–Siding
Muskwa
Pink–Mountain
Quintette
Tsenaglode

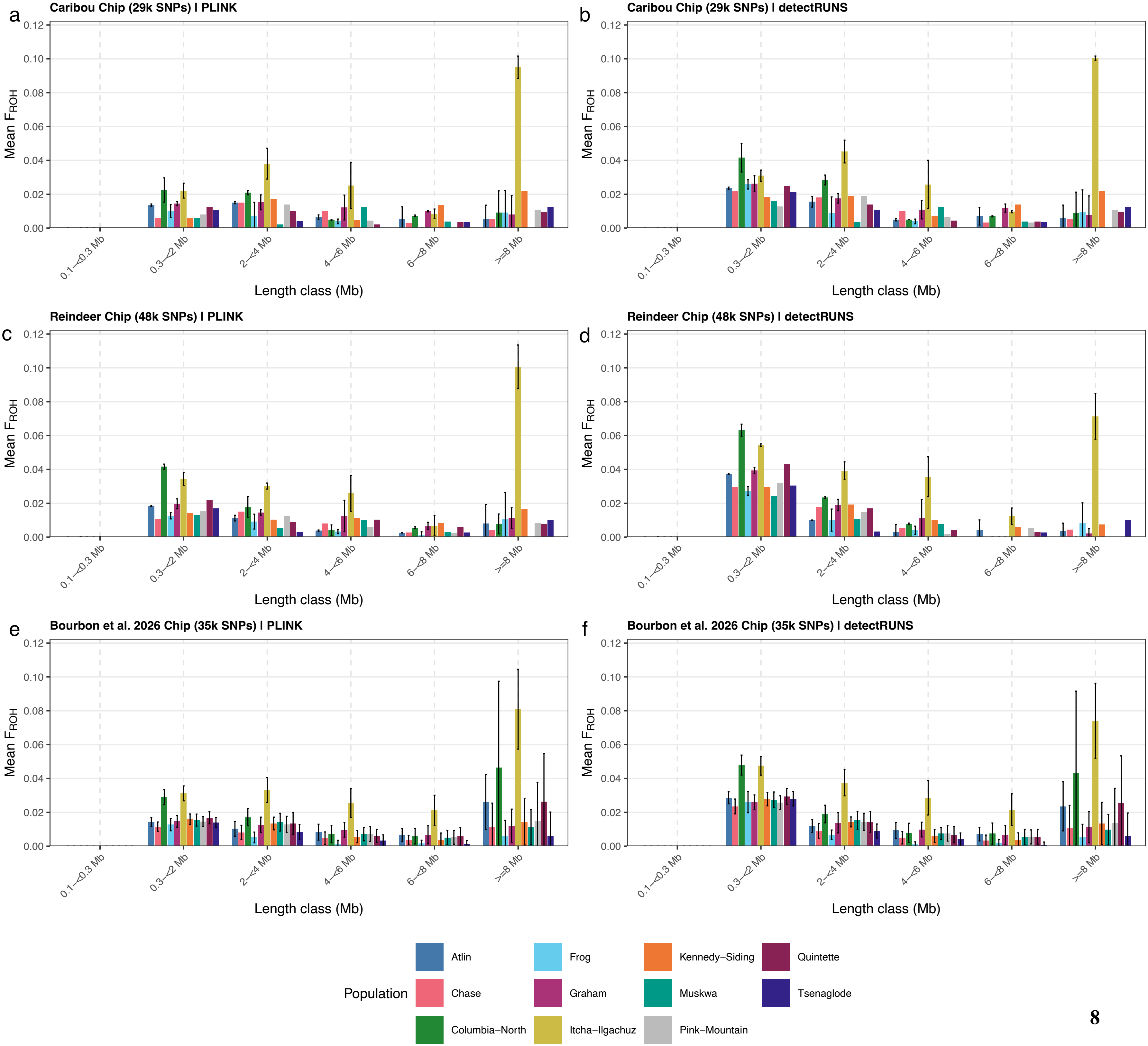

a
Caribou Chip (29k SNPs) | PLINK
Mean $F_{ROH}$
0.12
0.10
0.08
0.06
0.04
0.02
0.00
0.1–<0.3 Mb
0.3–<2 Mb
2–<4 Mb
4–<6 Mb
6–<8 Mb
>=8 Mb
Length class (Mb)
b
Caribou Chip (29k SNPs) | detectRUNS
Mean $F_{ROH}$
0.12
0.10
0.08
0.06
0.04
0.02
0.00
0.1–<0.3 Mb
0.3–<2 Mb
2–<4 Mb
4–<6 Mb
6–<8 Mb
>=8 Mb
Length class (Mb)
c
Reindeer Chip (48k SNPs) | PLINK
Mean $F_{ROH}$
0.12
0.10
0.08
0.06
0.04
0.02
0.00
0.1–<0.3 Mb
0.3–<2 Mb
2–<4 Mb
4–<6 Mb
6–<8 Mb
>=8 Mb
Length class (Mb)
d
Reindeer Chip (48k SNPs) | detectRUNS
Mean $F_{ROH}$
0.12
0.10
0.08
0.06
0.04
0.02
0.00
0.1–<0.3 Mb
0.3–<2 Mb
2–<4 Mb
4–<6 Mb
6–<8 Mb
>=8 Mb
Length class (Mb)
e
Bourbon et al. 2026 Chip (35k SNPs) | PLINK
Mean $F_{ROH}$
0.12
0.10
0.08
0.06
0.04
0.02
0.00
0.1–<0.3 Mb
0.3–<2 Mb
2–<4 Mb
4–<6 Mb
6–<8 Mb
>=8 Mb
Length class (Mb)
f
Bourbon et al. 2026 Chip (35k SNPs) | detectRUNS
Mean $F_{ROH}$
0.12
0.10
0.08
0.06
0.04
0.02
0.00
0.1–<0.3 Mb
0.3–<2 Mb
2–<4 Mb
4–<6 Mb
6–<8 Mb
>=8 Mb
Length class (Mb)
Population
Atlin
Chase
Columbia–North
Frog
Graham
Itcha–Ilgachuz
Kennedy–Siding
Muskwa
Pink–Mountain
Quintette
Tsenaglode

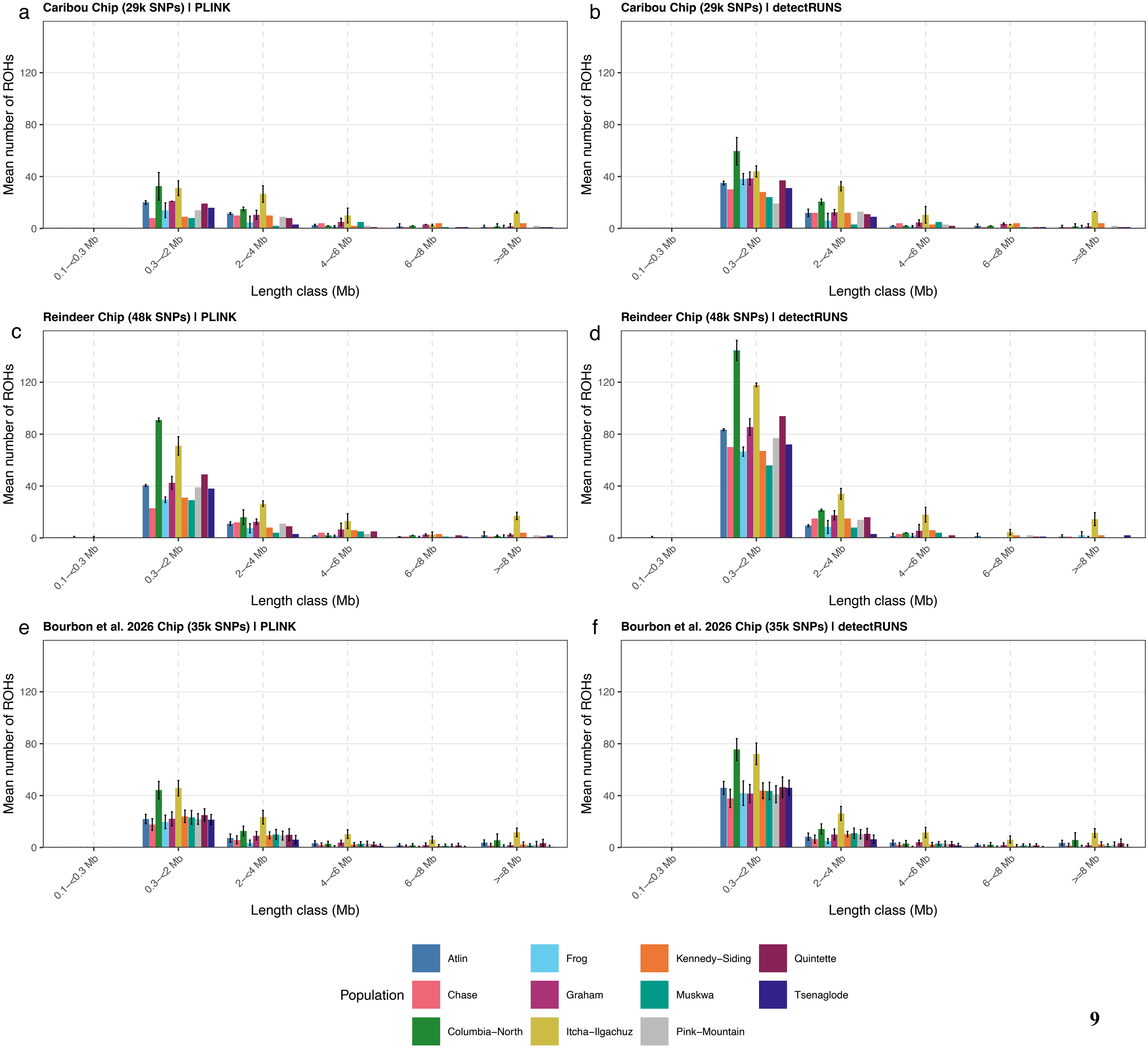

a
Caribou Chip (29k SNPs) | PLINK
Mean number of ROHs
0
40
80
120
0.1–<0.3 Mb
0.3–<2 Mb
2–<4 Mb
4–<6 Mb
6–<8 Mb
>=8 Mb
Length class (Mb)
b
Caribou Chip (29k SNPs) | detectRUNS
Mean number of ROHs
0
40
80
120
0.1–<0.3 Mb
0.3–<2 Mb
2–<4 Mb
4–<6 Mb
6–<8 Mb
>=8 Mb
Length class (Mb)
c
Reindeer Chip (48k SNPs) | PLINK
Mean number of ROHs
0
40
80
120
0.1–<0.3 Mb
0.3–<2 Mb
2–<4 Mb
4–<6 Mb
6–<8 Mb
>=8 Mb
Length class (Mb)
d
Reindeer Chip (48k SNPs) | detectRUNS
Mean number of ROHs
0
40
80
120
0.1–<0.3 Mb
0.3–<2 Mb
2–<4 Mb
4–<6 Mb
6–<8 Mb
>=8 Mb
Length class (Mb)
e
Bourbon et al. 2026 Chip (35k SNPs) | PLINK
Mean number of ROHs
0
40
80
120
0.1–<0.3 Mb
0.3–<2 Mb
2–<4 Mb
4–<6 Mb
6–<8 Mb
>=8 Mb
Length class (Mb)
f
Bourbon et al. 2026 Chip (35k SNPs) | detectRUNS
Mean number of ROHs
0
40
80
120
0.1–<0.3 Mb
0.3–<2 Mb
2–<4 Mb
4–<6 Mb
6–<8 Mb
>=8 Mb
Length class (Mb)
Population
Atlin
Chase
Columbia–North
Frog
Graham
Itcha–Ilgachuz
Kennedy–Siding
Muskwa
Pink–Mountain
Quintette
Tsenaglode

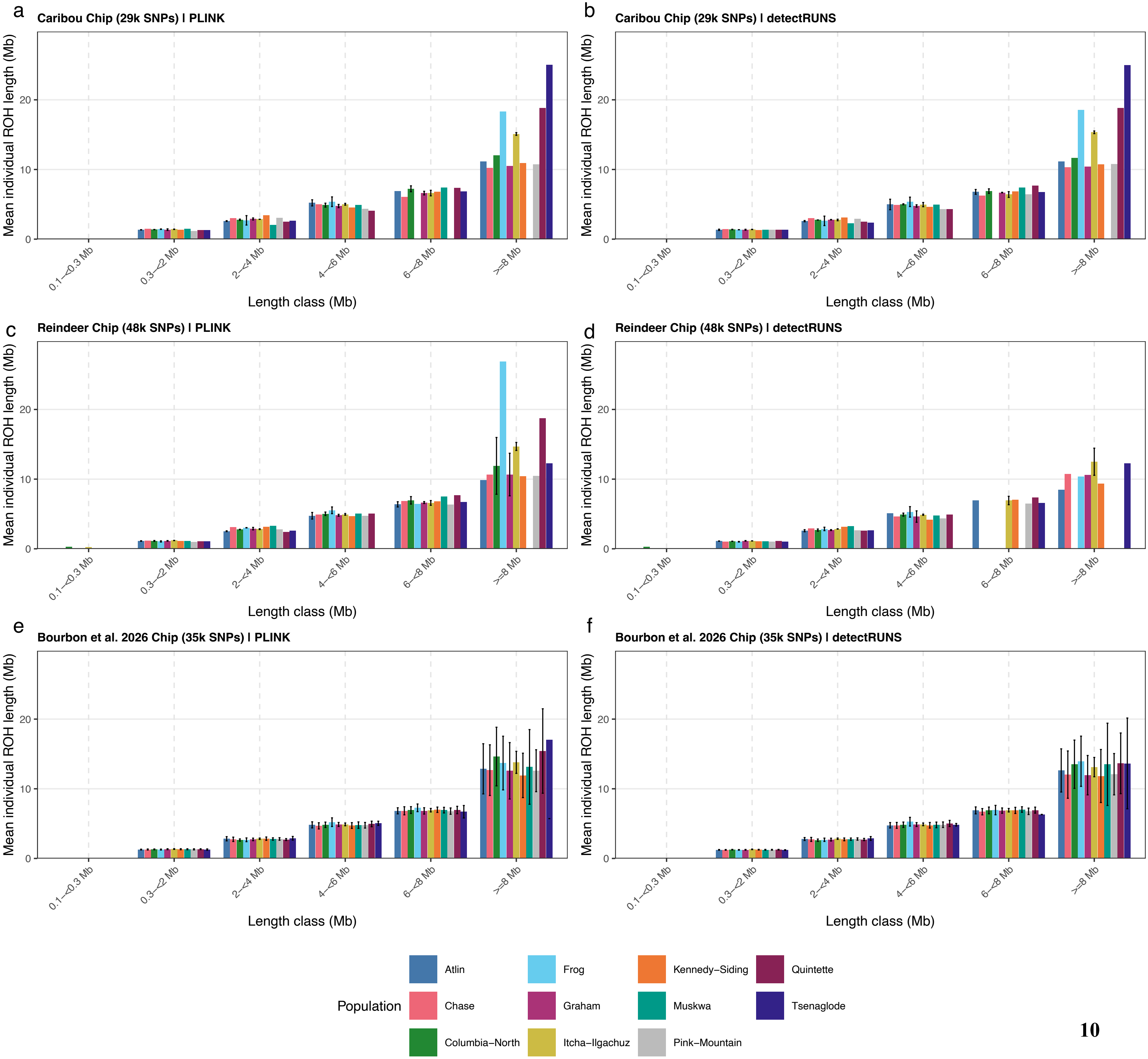

a
Caribou Chip (29k SNPs) | PLINK
Mean individual ROH length (Mb)
0
10
20
0.1–<0.3 Mb
0.3–<2 Mb
2–<4 Mb
4–<6 Mb
6–<8 Mb
>=8 Mb
Length class (Mb)
b
Caribou Chip (29k SNPs) | detectRUNS
Mean individual ROH length (Mb)
0
10
20
0.1–<0.3 Mb
0.3–<2 Mb
2–<4 Mb
4–<6 Mb
6–<8 Mb
>=8 Mb
Length class (Mb)
c
Reindeer Chip (48k SNPs) | PLINK
Mean individual ROH length (Mb)
0
10
20
0.1–<0.3 Mb
0.3–<2 Mb
2–<4 Mb
4–<6 Mb
6–<8 Mb
>=8 Mb
Length class (Mb)
d
Reindeer Chip (48k SNPs) | detectRUNS
Mean individual ROH length (Mb)
0
10
20
0.1–<0.3 Mb
0.3–<2 Mb
2–<4 Mb
4–<6 Mb
6–<8 Mb
>=8 Mb
Length class (Mb)
e
Bourbon et al. 2026 Chip (35k SNPs) | PLINK
Mean individual ROH length (Mb)
0
10
20
0.1–<0.3 Mb
0.3–<2 Mb
2–<4 Mb
4–<6 Mb
6–<8 Mb
>=8 Mb
Length class (Mb)
f
Bourbon et al. 2026 Chip (35k SNPs) | detectRUNS
Mean individual ROH length (Mb)
0
10
20
0.1–<0.3 Mb
0.3–<2 Mb
2–<4 Mb
4–<6 Mb
6–<8 Mb
>=8 Mb
Length class (Mb)
Population
Atlin
Chase
Columbia–North
Frog
Graham
Itcha–Ilgachuz
Kennedy–Siding
Muskwa
Pink–Mountain
Quintette
Tsenaglode
